# Translation of the abundant specialized proteins of particular cells causes cell-specific translational stress responses in *Caenorhabditis elegans*

**DOI:** 10.64898/2026.12.28.777178

**Authors:** Marina Kniazeva, Gary Ruvkun

## Abstract

While the diverse cells of eukaryotes share a universal translation machinery, many specialized cell types express proteomes with distinctive abundant proteins that challenge translational capacity. These distinct demands can challenge translation only in particular cell types. The ZIP-2 bZIP transcription factor senses translational elongation defects in all *Caenorhabditis elegans* cell types to activate a transcriptional defense response. Here, using a large scale genetic screen, we sought any mutation in any gene that can activate the ZIP-2 translational elongation rate detector, even in only one particular cell type. We identified a mutation in *tftc-5* that activates ZIP-2 only in five secretory pharyngeal gland cells. *tftc-5* encodes a conserved TFIIIC subunit required for RNA polymerase III-mediated transcription of all 500 tRNA genes in all cells, but the mutant allele is an amino acid substitution mutation that slows translational elongation to activate ZIP-2 only in these gland cells. These secretory cells express abundant cysteine-rich proteins, suggesting an unusually high demand for cysteinyl-tRNA production in those cells. Consistent with this model, reduction of cysteine metabolism reproduced or broadened ZIP-2 activation. Thus, the reduced tRNA biogenesis of the *tftc-5* mutation exposes a mismatch between local proteomic demand and translational capacity of gland cells.

## Introduction

While the ribosome and the translation of proteins are universal across all cell types and all organisms in biology, specialized production of proteins in particular cells can challenge the simple textbook view of translation of mRNA into proteins. This is especially true when translated proteins are localized to specialized subcellular domains, such as transmembrane proteins, or when specialized cells translate often abundant proteins with skewed amino acid compositions. More broadly, protein synthesis must be balanced with the biochemical needs of each cell. Although translational stress is often viewed as a global consequence of impaired ribosome function, amino acid limitation, or reduced tRNA availability, different tissues may experience these perturbations differently. This is because each cell type expresses a distinct suite of proteins, and therefore places distinct demands on amino acids, charged tRNAs, codon decoding, and transcript-specific translational control.

Many microbial toxins inhibit translation, most especially the production of secreted or membrane-localized proteins which function at many levels of eukaryotic antibacterial defense. Eukaryotic cells that mount defenses against viruses and pathogenic bacteria often rely on secretion of such defense response proteins. The induced transcripts of these host pathogen response genes must be translated, often at the SEC-61 translocon for secretion of nascent proteins from the endoplasmic reticulum, making pathogen-mediated inhibition of translation at the ER a potent anti-host-defense strategy. Host secretory cells are therefore at the epicenter of a highly evolved battleground of microbial attack and host defense. Accordingly, these pathways have evolved sensitive detectors of microbial attacks and responses to those detected attacks.

The *C. elegans* ZIP-2 transcription factor acts in a pathogen response pathway that is a highly evolved detector of disruptions to translation by pathogen-produced drugs, toxins, or host mutations that activate or disable these pathogen-response pathways ^1–6^. Activation of ZIP-2 for DNA binding and induction of downstream target genes depend on slowed translational elongation of an upstream and overlapping open reading frame (oORF) ^2,5^. This slowing of oORF translational elongation, caused for example, by microbial toxins such as hygromycin, causes a +1 frameshift into an overlapping downstream main open reading frame (mORF) encoding a bZIP DNA-binding domain, which allows this frameshifted ZIP-2 fusion protein to bind DNA. The oORF to mORF frameshifted protein fusion mediates DNA binding and up-regulation of defense response genes to detoxify a toxin or defend against a bacterial virulence factor attack on translational elongation. This oORF to mORF frameshifted protein is the activated ZIP-2 product, normally induced by a translational elongation defect, triggered by a protein or chemical inhibitor of elongation. In ribosome profiles of wild type, no ribosomes translate the downstream mORF; only the oORF is translated until its earlier stop codon, generating no bZIP DNA binding domain and an early stop codon from oORF that causes nonsense-mediated decay of the wild type *zip-2* mRNA ^5,7^. It is slowed translational elongation on oORF that induces a +1 frameshift to the mORF open reading frame, to now produce the oORF mORF fusion protein with its C-terminal bZIP domain.

One ZIP-2-dependent target gene we have used to view ZIP-2 activation is the transcriptional reporter *Ppgp-5::GFP* ^4^. *pgp-5* encodes an ABC transporter, an element in the xenobiotic detection and response pathway, which pumps toxins out of the cell experiencing translational inhibition by a microbial toxin ^8^. *pgp-5::GFP* is only activated in animals treated with translational elongation inhibitors or mutations that disrupt translational elongation, but not by defects in translational initiation ^2,5^. This system makes it possible to search for responses to translational defects that are pancellular or limited to particular cells, if translational challenges are particular to one cell type.

Particular translational inhibitors or mutations produce distinct spatial patterns of ZIP-2 activation ^5^. Hygromycin exposure activates *pgp-5::GFP* in the pharynx and intestine in a dose-dependent manner (Fig. 1a); mutations affecting aminoacylation of tRNAs or translational elongation activate ZIP-2 in the intestine, and a *zip-2* mutation that eliminates the oORF start codon activates ZIP-2 for *pgp-5::GFP* expression in all cell types (Fig. 1b).

**Figure 1.**
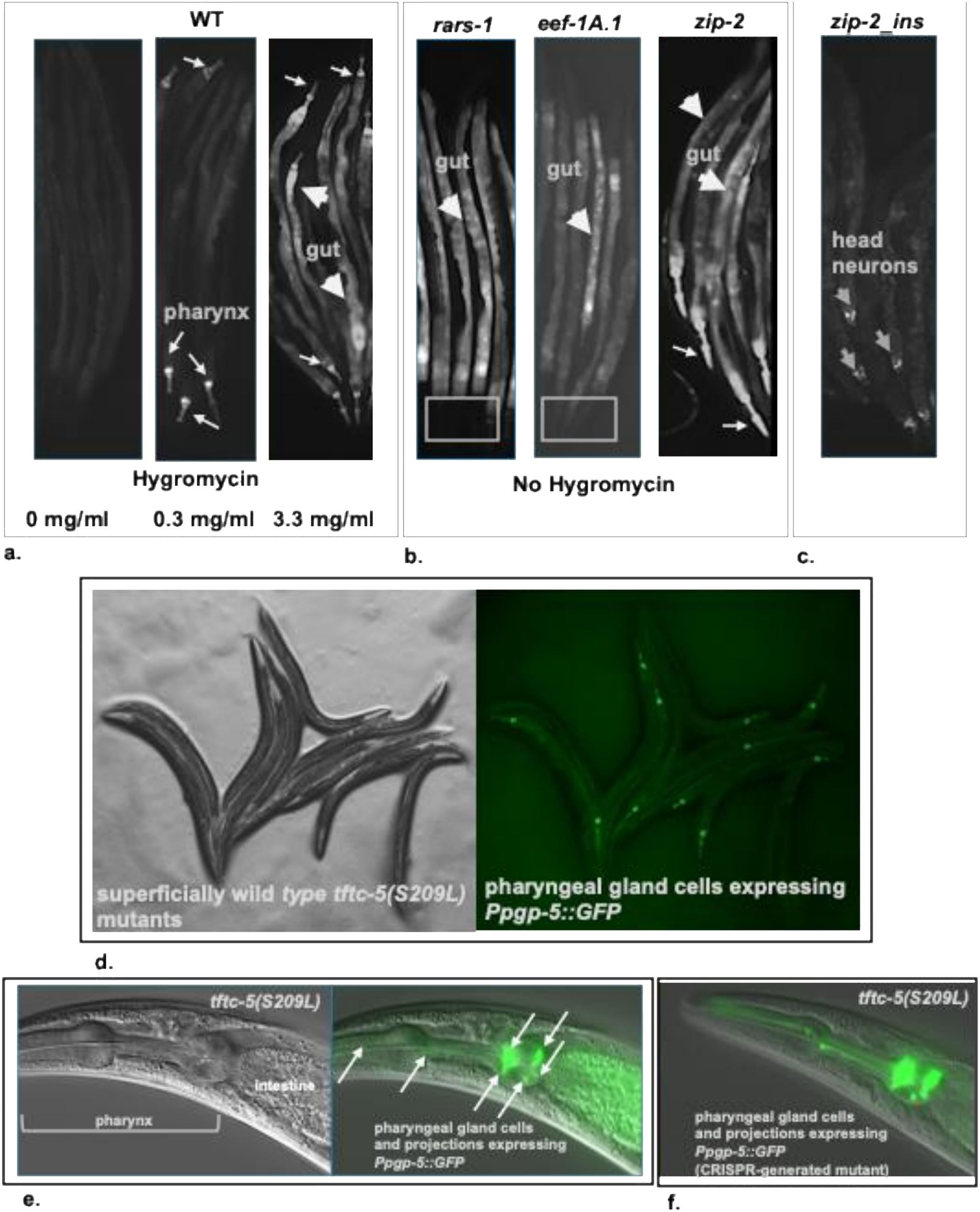
ZIP-2-mediated translational stress response is tissue-specific. GFP images of *C. elegans* expressing the *Ppgp-5::GFP* reporter gene under the indicated conditions show that ZIP-2 activation is tissue-specific rather than uniform. **a.** The *Ppgp-5::GFP* reporter of ZIP-2 activity is shown under standard growth conditions (left panel), after treatment with a low concentration of hygromycin (0.3 mg/ml; center panel), and after treatment with a high concentration of hygromycin (3.3 mg/ml; right panel). The low hygromycin concentration stimulates *Ppgp-5::GFP* expression in the pharynx (arrows), whereas the high hygromycin concentration activates *Ppgp-5::GFP* expression both the pharynx and the gut (arrowheads). **b.** *rars-1(gc47)* or *eef-1A.1(qu145)* mutants, which alter arginyl-tRNA synthetase or eukaryotic elongation factor 1-alpha function, respectively, stimulate ZIP-2 activation in the gut but not in the pharynx (left and central panels). Rectangles indicate the body regions corresponding to the pharynx. In contrast, ZIP-2 is constitutively and broadly activated in *zip-2(mg712)* mutants lacking the oORF ATG start codon, leading to expression of the downstream main open reading frame (mORF) of *zip-2* bearing the DNA-binding bZip domain (right panel). ***c.*** A mutation in *zip-2(mg812)* that shortens the oORF sequence by introducing a premature stop codon 31 nucleotides upstream of the mORF activates *zip-2* specifically in a subset of neurons, most prominently in head neurons (arrows). **d-f.** A single-amino acid substitution mutation in *tftc-5* (S209L) drives pharyngeal gland-specific activation of ZIP-2. **d.** and **e**. DIC and GFP images of the *tftc-5(S209L)* mutant identified in the genetic screen show selective induction of *Ppgp-5::GFP* in pharyngeal gland cells and their projections. Panels **d**. and **e**. show low- and high-magnification images, respectively. **f**. A CRISPR-engineered *tftc-5(S209L)* allele recapitulates the pharyngeal gland-specific induction of the *Ppgp-5::GFP* reporter.

ZIP-2 mutations can also activate the gene in a cell-type-specific manner. A *zip-2(mg812)* mutation that shortens the upstream overlapping open reading frame by introducing a premature stop codon in oORF 31 nucleotides upstream of the mORF ATG induces *pgp-5::GFP* in a subset of neurons, most prominently in the head (Fig. 1c and Supplementary Figure 1). This neuronal pattern suggests that ZIP-2 can be activated through cell-specific changes in *zip-2* mRNA decoding, in addition to a generalized limitation of charged tRNAs or rates of translational elongation. These results suggest that ZIP-2 does not report a single uniform stress state but instead reveals multiple cell-type-specific constraints on translation.

These distinct spatial patterns suggested that ZIP-2 could be used to identify mutations that expose cell- or tissue-specific translational vulnerabilities. Here we use a ZIP-2 reporter gene activation to detect new mutations that activate this pathogen-response pathway, and to map tissue-specific translational stress responses in vivo. Our forward genetic screen for mutations that activate *Ppgp-5::GFP* in any *C. elegans* cell identified a *tftc-5(S209L)* substitution mutation that produced a strikingly restricted response in the five pharyngeal gland cells (Fig. 1d). TFTC-5 is a conserved subunit of the TFIIIC complex required for RNA polymerase III-dependent tRNA and 5S RNA gene transcription ^9^. The protein sequence flanking S209 is conserved in diverse nematodes, with S to T substitutions in divergent nematodes, but S/T209 is only conserved in the Nematoda.

The *tftc-5(S209L)* phenotype provided an opportunity to examine how a predicted modest reduction in particular or diverse tRNAs in this viable mutant can expose tissue-specific translational vulnerability. Our results support a model that pharyngeal gland cells are especially sensitive to translational elongation defects because their secretory proteome creates unusually high demand for cysteine-rich secreted protein synthesis. These cells express very abundant transcripts encoding cysteine-rich proteins, including PHAT family proteins. In addition, the cysteine tRNA gene copy number in *C. elegans* is relatively low compared to all other tRNAs. Pharmacological perturbation of cysteine metabolism and N-acetyl cysteine treatment further suggest that the key limitation is not simply free cysteine availability but the balance between cysteine supply, tRNA abundance, cysteinyl-tRNA charging capacity, and translational demand.

Together, these findings indicate that translational stress responses are organized by the match between cell-type-specific proteomic demand and the translational machinery available to meet that demand.

## Results

### A genetic screen for mutants that activate the translational elongation sensor gene ZIP-2 reveals tissue-specific translational stress responses in highly secretory gland cells

To identify mutants that reveal cell or tissue-specific translational vulnerabilities, we screened for mutants with cell-specific or spatially restricted *zip-2* activation of the *Ppgp-5::GFP* reporter gene. From a screen of 12,000 haploid genomes in the F2 generation after an EMS point mutagenesis for homozygous or heterozygous mutations that activate the *Ppgp-5::GFP* reporter gene in particular patterns of *C. elegans* cells, one mutant showed strong GFP expression in a small number of cells within the pharynx. The C. elegans pharynx is an organ specialized for feeding, with 20 muscles, 20 neurons, 18 epithelial, and 5 pharyngeal gland cells ^10^.

These cells were identified as the five pharyngeal gland cells represented by three g1 and two g2 classes of gland cells (Fig. 1d and 1e) ^11,12^. Whole-genome sequencing of this mutant identified a 622C-to-T substitution in *tftc-5*, causing a serine-to-leucine substitution at position 209 of this 433 amino acid RNA polymerase III subunit (named General transcription factor 3C polypeptide 5 in mammals) that mediates the expression of all tRNA and 5S RNA genes in animals ^13,14^. To prove that the *tftc-5* mutation and not the hundred other EMS-driven nucleotide substitution mutations in the genome causes the activation of *Ppgp-5::GFP* expression in the gland cells, we used CRISPR to reintroduce only the *tftc-5(S209L)* mutation into a *tftc-5(+)* strain carrying *Ppgp-5::GFP* (generating the *tftc-5(mg816)* allele). This *tftc-5(S209L)* mutation recapitulated the gland-cell specific *Ppgp-5::GFP* reporter activation (Fig. 1f). Thus, the *tftc-5(S209L)* mutation causes the gland-cell specific *Ppgp-5::GFP* reporter activation. We confirmed that this activation is ZIP-2-dependent by crossing the *tftc-5(S209L)* mutation into *zip-2(tm4248)* null mutants, which completely abolished *Ppgp-5::GFP* reporter expression.

*tftc-5* encodes a conserved subunit of the multi-subunit transcription factor TFIIIC, which recruits RNA polymerase III to tRNA and 5S rRNA genes, to mediate the abundant transcription of all tRNAs and the 5S ribosomal RNA, one of 3 rRNAs (18S, 28S, 5S) of the ribosome ^13,14^. *C*. *elegans* TFTC-5 is orthologous to mammalian GTF3C5. TFTC-5 functions with other TFIIIC subunits, including TFTC-1 and TFTC-3 ^15^. Complete loss of *tftc-5* function causes severe sterility as observed in the *tftc-5(gk5467)* deletion mutant ^16^, whereas *tftc-5(S209L)* animals are viable and superficially wild type, indicating that S209L is a probable hypomorphic allele. The serine at position 209 is conserved (or substituted to T209) in dozens of nematode species but not conserved as Ser or Thr in other invertebrate or vertebrate animals. Consistent with the interpretation that S209L is a weak allele, further depletion of *tftc-5* by feeding *tftc-5* dsRNA to inactivate the gene by RNA interference enhanced *Ppgp-5::GFP* reporter activation and expanded its cellular focus from the pharyngeal gland cells to also include the intestine (Fig. 2a and 2b). This RNAi-enhanced inactivation of *tftc-5* also caused complete or partial sterility in 100% of animals (Fig. 2c and 2d), suggesting that RNAi depletion of TFTC-5 impaired tRNA production far more than the S209L TFTC-5 substitution mutation.

**Figure 2.**
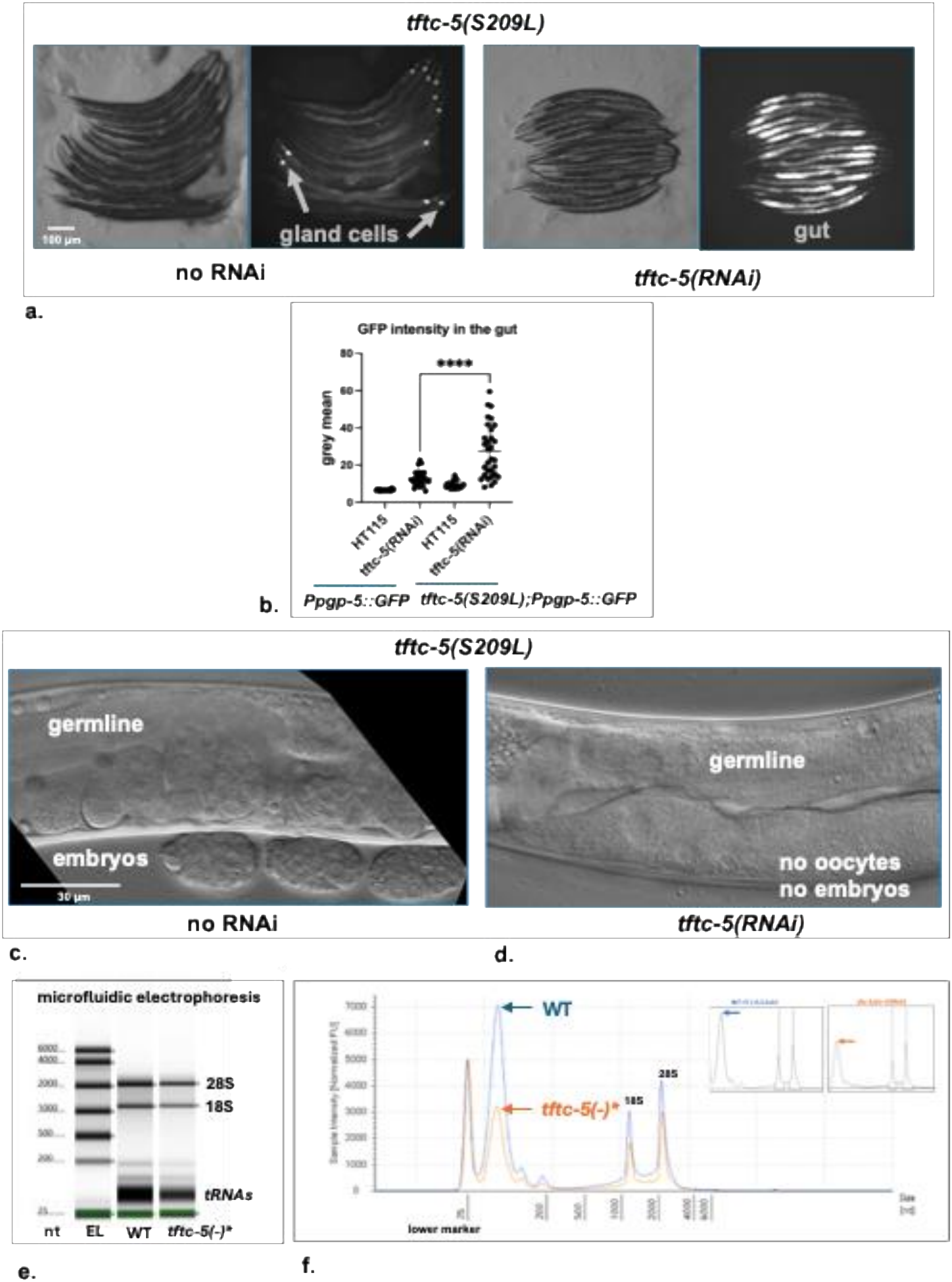
The phenotypes associated with reduction of *tftc-5* function. **a.** Fluorescence images of *tftc-5(S209L); Ppgp-5::GFP* animals suggest that *tftc-5(S209L)* is a hypomorphic allele. GFP signal is detected using a UV-light filter, with arrows indicating representative pharyngeal gland cells. **b.** Quantification of mean GFP fluorescence intensity in the intestine of the indicated strains grown under the indicated RNAi conditions. **c** and **d**. DIC images of gonads in *tftc-5(S209L)* mutants. **c.** Normal structure of gonads and developing embryos in untreated mutants. **d.** A degenerated gonad failing to produce oocytes in animals treated with *tftc-5(RNAi)*. **e.** Microfluidic electrophoresis analysis of total RNA shows bands corresponding to 28S rRNA, 18S rRNA, and a lower-molecular-weight RNA species of approximately 70 nt produced from the more than 500 *C. elegans* tRNA genes of 48 types (recognized by 20 different tRNA synthetases, one for each amino acid), including the 13 cysteine anticodon GCA tRNAs that decode both UGC and UGU Cys codons (because the ACA Cys codon tRNA is missing from all eukaryotes) ^17,18^. RNA was prepared from untreated parental *Ppgp-5::GFP* animals (wild type) and *tftc-5(S209L)* mutants treated with *tftc-5* RNAi, referred to as *tftc-5(-)*. **f.** Quantification of electrophoretic band intensities shows an approximately twofold reduction in tRNA abundance in *tftc-5(RNAi)* samples compared with WT, showing that the *tftc-5* gene activity is necessary for normal tRNA expression. The inset shows the data normalized to 18S and 28S RNA levels.

The regulation of tRNA biosynthesis in eukaryotes is very different than regulation of mRNAs. In *C. elegans*, there are 568 tRNA genes representing 48 different anticodon classes, similar to tRNAs across the eukaryotes ^17,18^. While the triplet genetic code predicted 64 possible codons, minus the 3 stop codons, 16 tRNA anticodon types are absent in nearly all eukaryotic genomes. Other anticodons of isoaccepting tRNAs are edited to allow the corresponding codons of the missing tRNAs to be recognized by this abridged tRNA collection by wobble base-pairing ^17,18^. The 568 *C. elegans* tRNA genes of 48 types are distributed across the genome in hundreds of small clusters, sometimes containing distinct classes of tRNA anticodons and sometimes containing duplicated tRNAs of particular anticodon types.

The 5S RNA genes are also regulated by the TFIIIC proteins and are also multicopy. But these 5S genes are of only one class and, in contrast to the widely distributed tRNA genes, are localized to a single 167-unit 300 kb tandem array. The TFIIIC subunits that activate expression of the tRNA and 5S RNA genes recognize promoter elements located within these genes to activate expression of these RNAs, rather than upstream as in protein coding genes ^19^.

### Reduced TFIIIC-dependent tRNA transcription exposes tissue-specific sensitivity to tRNA availability

The highly restricted pattern of ZIP-2 activation only in secretory gland cells by the tftc-5(S209L) mutation, caused most likely by the frameshift of oORF to the downstream DNA binding mORF of *zip-2,* only in those five cells, suggested that the pharyngeal gland cells are especially sensitive to this molecular defect in tRNA translation. Because *tftc-5(S209L)* mutants displayed no gross abnormalities apart from aberrant activation of *Ppgp-5::GFP* expression in the gland cells, we hypothesized that this amino acid substitution causes only a partial reduction in abundance of tRNAs, rather than the severe reduction predicted for a complete loss of *tftc-5* function. To test the role of TFTC-5 in tRNA biogenesis under stronger loss-of-function conditions, we depleted *tftc-5* by RNAi in *tftc-5(S209L)* mutants and measured tRNA abundance. Consistent with the lethality observed in *tftc-5(RNAi)*-treated mutants, the combined abundance of all tRNAs decreased by 50% (Fig. 2e and 2f). These results confirm that a stronger reduction of TFTC-5 by RNAi inactivation of the gene impairs tRNA production and support the interpretation that the S209L allele is a physiologically meaningful, partial loss-of-function allele. However, because tRNA abundance was measured after additional *tftc-5* RNAi, the magnitude of any reduction caused by S209L alone was not determined. This genetic result suggests that pharyngeal gland cells respond to even subtle perturbations in tRNA synthesis to reveal a cell-type-specific vulnerability. *tftc-5(S209L)* provided a genetic means to test how partial impairment of TFIIIC-dependent tRNA transcription induces the gland cell-specific translational stress revealed by gland cell activation of *Ppgp-5::GFP*.

A follow-up genetic screen for suppression of the *tftc-5(S209L)* mutant gland cell activation of *Ppgp-5::GFP* identified a *tftc-3(E109K)* mutation among approximately 12,000 haploid genomes carrying the parental *tftc-5(S209L)* mutation. The causative nature of the mutation was confirmed using a CRISPR-generated *tftc-3(E109K);tftc-5(mg816)* double mutant strain (designated *tftc-3(mg843*)). Because TFTC-3 and TFTC-5 are subunits of the same TFIIIC complex ^15^, the suppressor mutation in *tftc-3* may compensate for the specific structural or functional defect caused by the TFTC-5 S209L substitution. The suppression was allele-specific: *tftc-3(E109K)* did not suppress *Ppgp-5::GFP* reporter activation caused by hygromycin treatment (Supplementary Figure 2), indicating that it does not provide a general bypass of ZIP-2 activation. This genetic specificity indicates that the gland-cell phenotype results from a defined defect in TFIIIC-dependent tRNA production rather than non-specific activation of the ZIP-2 reporter.

We also found that the *tftc-5(S209L)* mutation partially suppressed both reduced brood size and ZIP-2-dependent *Ppgp-5::GFP* activation in the *rars-1(gc47)* mutant, which weakly impairs arginyl-tRNA synthetase function ^20^, further supporting the model that tRNA pool balance tunes translational elongation stress (Supplementary Data and Supplementary Figure 3). Thus, ZIP-2 activation is sensitive to the balance between tRNA abundance and aminoacylation capacity. Although reduced tRNA availability in *tftc-5(S209L)* mutants may extend beyond the gland cells, tissue-level ZIP-2 output is also constrained by post-transcriptional regulation. Inhibiting nonsense-mediated decay of mRNAs via *smg-1(RNAi)* unmasked intestinal ZIP-2 activation in *tftc-5(S209L)* animals but not in wild-type controls (Supplementary Figure 4). This demonstrates that tissue-specific ZIP-2 expression reflects a combination of local translational stress and transcript stability.

### The pharyngeal gland secretory proteome predicts high cysteinyl-tRNA demand

The selective sensitivity of pharyngeal gland cells to *tftc-5(S209L)* raised the question of why these cells are especially vulnerable to modest reductions in tRNA abundance or regulation. The five pharyngeal gland cells share expression of the master transcription factor HLH-6, which regulates the transcription of secreted mucin-like proteins that support pharyngeal function ^11^. Their specialized secretory identity suggested that their proteomic output might impose unusual translational demands.

Analysis of single-cell mRNA-sequencing data ^21^ across all *C. elegans* cell types showed that highly expressed genes in adult pharyngeal g1 gland cells encode proteins enriched in cysteine. Among these are the 100 to 300 amino acid long secreted PHAT proteins, which contain multiple ShK domains ^11^ and can reach cysteine counts of 7–15%, far above the average cysteine frequency in proteomes (Table 1 and Supplementary Table 1). These PHAT genes share upstream HLH-6 binding sites required for their expression in gland cells ^11^. Although g2 cells express fewer PHAT transcripts, they also produce other transcripts encoding cysteine-enriched secretory proteins at high levels (Supplementary Table 2).

**Table 1.**
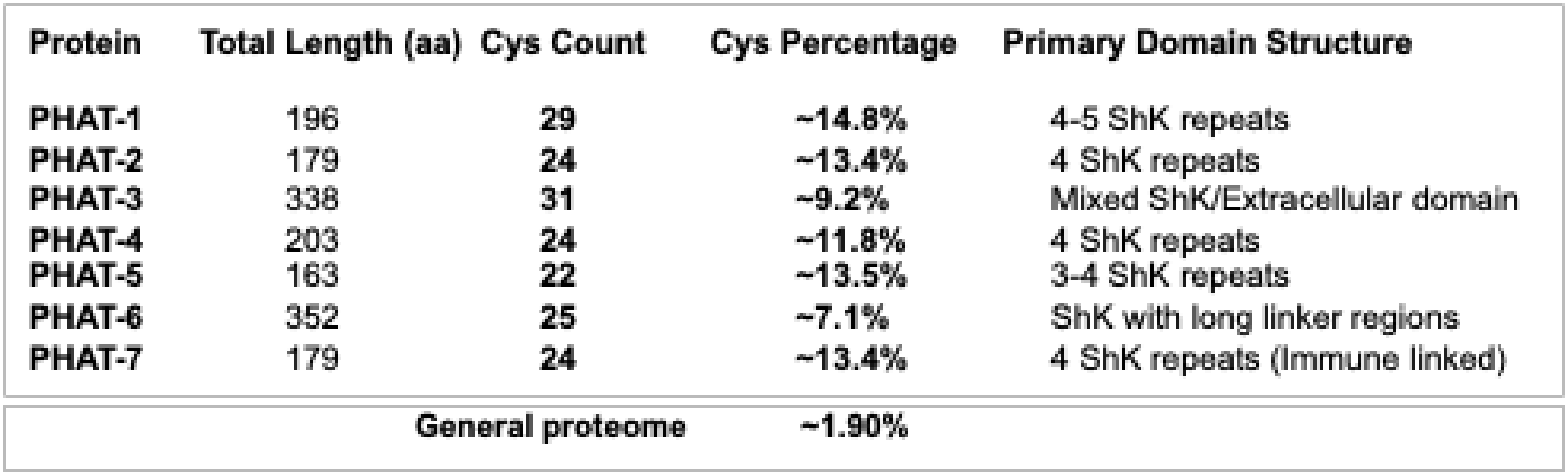
Elevated Cysteine Content in g1 Pharyngeal Gland PHAT Proteins.

| **Protein** | **Total Length (aa)** | **Cys Count** | **Cys Percentage** | **Primary Domain Structure** |
|---|---|---|---|---|
| **PHAT-1** | 196 | **29** | **~14.8%** | 4-5 ShK repeats |
| **PHAT-2** | 179 | **24** | **~13.4%** | 4 ShK repeats |
| **PHAT-3** | 338 | **31** | **~9.2%** | Mixed ShK/Extracellular domain |
| **PHAT-4** | 203 | **24** | **~11.8%** | 4 ShK repeats |
| **PHAT-5** | 163 | **22** | **~13.5%** | 3-4 ShK repeats |
| **PHAT-6** | 352 | **25** | **~7.1%** | ShK with long linker regions |
| **PHAT-7** | 179 | **24** | **~13.4%** | 4 ShK repeats (Immune linked) |
|  |  | **General proteome** | **~1.90%** |  |

The cysteine-rich PHAT proteins are predicted to have a high demand for cysteine-charged tRNAs during their translation in the gland cells. Consistent with this idea, *cars-1*, which encodes cysteinyl-tRNA synthetase, is among the most highly expressed aminoacyl-tRNA synthetases in g1 cells and is also elevated in g2 cells (Supplementary Table 3). Cysteine tRNA genes are relatively low in copy number in the *C. elegans* genome, 13 tRNA genes with the anticodon GCA and no tRNA genes with the anticodon ACA (Supplementary Table 4). Together, these observations support the hypothesis that high expression of transcripts encoding cysteine-rich proteins, combined with limited cysteine-tRNA gene expression in the *tftc-5(S209L)* mutant, creates a translational bottleneck in gland cells when TFIIIC-mediated tRNA gene transcription is partially reduced *tftc-5(S209L)* mutant.

### A decrease in cysteine biosynthesis reveals a cysteinyl-tRNA-dependent translational limitation in gland cells

To test whether reducing cysteine levels can activate ZIP-2 in pharyngeal gland cells, we treated animals carrying the *Ppgp-5::GFP zip-2* activation reporter gene, but not carrying the *tftc-5(S209L)* mutation, with DL-propargylglycine (PAG), an irreversible CTH-2 inhibitor that blocks the production of cysteine from cystathionine. We observed that 10% of PAG-treated *tftc-5(+);zip-2(+);Ppgp-5::GFP* animals, showed gland-specific *Ppgp-5::GFP* expression that mimics the *tftc-5(S209L)* mutant (Fig. 3a). But most treated animals showed broader induction in the gut and in other pharyngeal cells, possibly masking gland cell induction (Fig. 3b and 3c), the characteristic pharyngeal gland cell response indicates that a defect in cysteine metabolism can activate ZIP-2 specifically in the gland cells.

**Figure 3.**
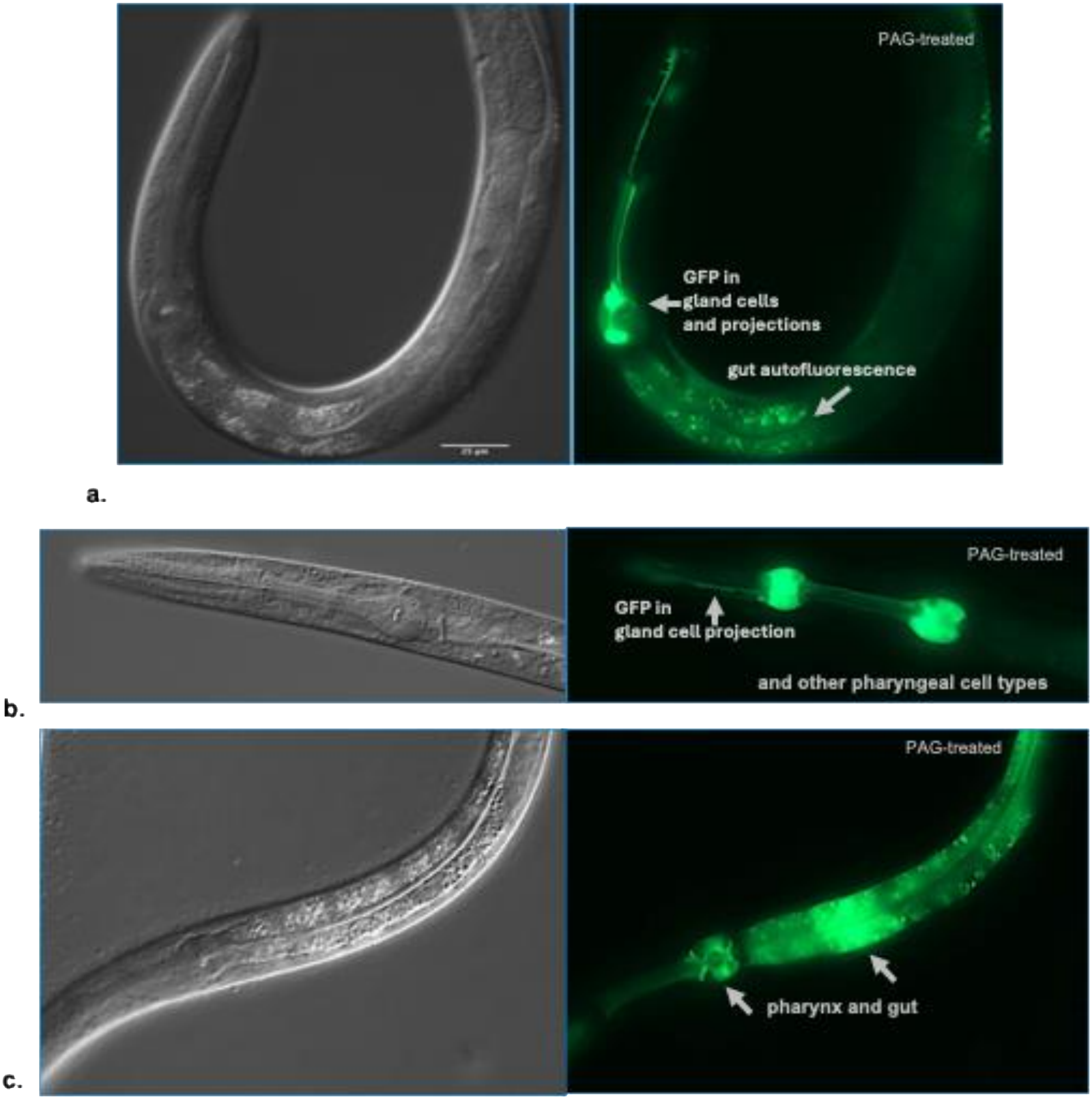
PAG exposure can phenocopy the pharyngeal gland expression of *Ppgp-5::GFP* observed in *tftc-5(S209L)* mutants **a-c.** DIC and GFP images show *Ppgp-5::GFP* expression detected under GFP filter. a. Reporter expression specifically in the pharyngeal gland cells {see Fig. 2). **b.** and c. Broader reporter expression was also observed in PAG treated animals.

We also tested whether increasing cysteine availability could suppress gland-cell ZIP-2 activation in *tftc-5(S209L)* mutants. Treatment of tftc-5(S209L) mutant animals with 15 mM N-acetyl cysteine, a source of external cysteine, for 24 hours did not rescue gland-specific *Ppgp-5::GFP* expression. Instead, N-acetyl cysteine treatment also induced *Ppgp-5::GFP* expression in the intestine of *tftc-5(S209L)* mutants (Fig. 4a and 4b), while *tftc-5(+)* animals carrying *Ppgp-5::GFP* did not show this response (Fig. 4c and 4d). These results argue against a simple model in which gland-cell ZIP-2 activation is caused only by insufficient free cysteine, and is more consistent with the model that reduced TFTC-5 function limits the capacity to maintain sufficient <u>cysteine-charged tRNA</u> pools when cysteine-rich protein synthesis demand is high. Under this model, PAG and N-acetyl cysteine perturb the balance among cysteine availability, tRNA abundance, and charging capacity in different ways.

**Figure 4.**
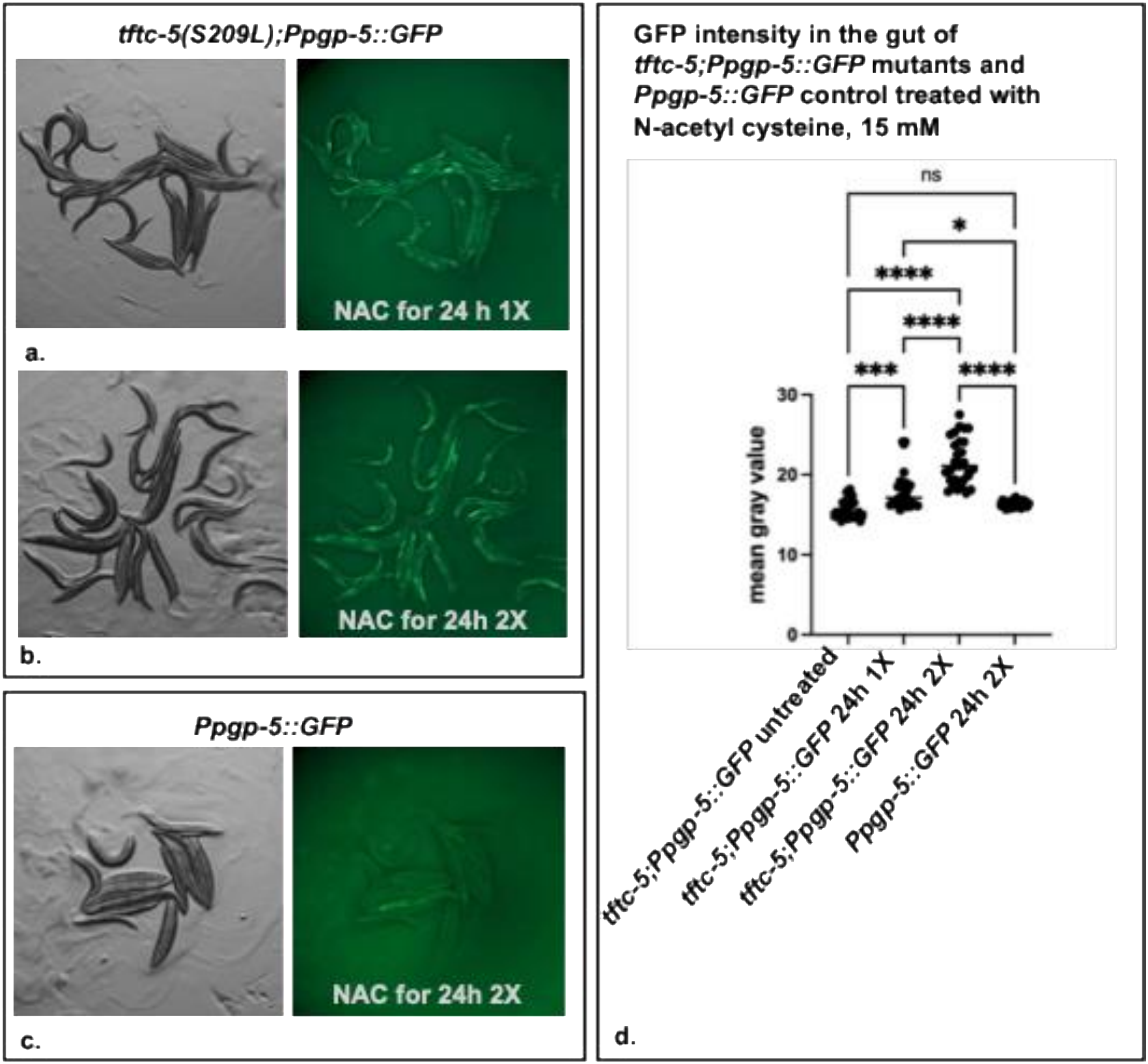
NAC treatment activates *zip-2* in the gut of *tftc-5* mutants but not in wild type animals, as indicated by intestinal *Ppgp-5::GFP* expression. a and b. DIC and GFP mages of *tftc-5(S209L)* mutants treated with one dose of NAC for 24 hours (a) or with two consecutive dozes for 24 hours each **(b)**. **c.** Wild type animals carrying *Ppgp-5::GFP* treated with two consecutive dozes of NAC for 24 hours each. **d.** Quantification of GFP intensity in the intestine of the control and NAC-treated animals.

## Discussion

This study suggests a model that translational stress detectors such as ZIP-2 respond both to cell-type-specific proteomic demand and the translational resources available to meet that demand. Rather than activating uniformly across the animal, the ZIP-2 pathway responds in distinct tissues depending on the translational demands of those specialized cells. Hygromycin exposure, mutations affecting aminoacylation and translational elongation, and altered *zip-2* transcript architecture each produced different spatial patterns of reporter activation, indicating that ZIP-2 integrates both metabolic and transcript-specific inputs.

The *tftc-5(S209L)* mutant revealed a particular example of this principle. TFTC-5 is part of the conserved TFIIIC complex required for tRNA gene transcription, and the S209L substitution mutation is predicted to partially reduce TFIIIC function. Although this defect affects a general component of the translational machinery, the strongest ZIP-2-mediated *Ppgp-5* promoter*::GFP* reporter activation occurs in the five pharyngeal gland cells. This indicates that modest reductions in tRNA production can uncover highly localized translational vulnerabilities.

The gland-cell phenotype is likely explained by the specialized secretory proteome of these cells. Pharyngeal gland cells express abundant cysteine-rich proteins, including PHAT family proteins and other secreted factors. PHAT proteins contain ShK-like domains, a compact disulfide-stabilized fold first characterized in the sea-anemone, *Stichodactyla helianthus,* toxin ShK as a potassium-channel blocker ^22^. Related ShK-domain proteins are present occur in parasitic nematodes, including secreted/gland-associated proteins ^23^, and in at least one mammalian protein, MMP23, where the ShK-like domain can modulate K^+^ channels ^24^. However, in *C. elegans* pharyngeal gland proteins, the likely relevance of this domain is not toxin-like activity but its cysteine-rich, structurally stable architecture, which contributes to the unusually high demand for cysteine and for cysteine-charged tRNAs in the gland-cell proteome. Because cysteine tRNA gene copy number is relatively limited, and because *tftc-5(S209L)* reduces overall tRNA production, gland cells may reach a cysteinyl-tRNA-dependent capacity threshold before other tissues.

The cysteine perturbation experiments refine this model. PAG treatment shows that lowering cysteine levels can induce gland-cell ZIP-2 activation, consistent with the high cysteine demand of these cells. However, N-acetyl cysteine does not suppress the gland phenotype in *tftc-5(S209L)* animals and instead induces intestinal reporter activation in the mutant background. This indicates that the relevant limitation is not simply free cysteine availability. Rather, the stress response likely reflects an imbalance among cysteine supply, tRNA abundance, aminoacylation capacity, and the demand imposed by cysteine-rich protein synthesis.

The genetic interactions further support the idea that tRNA pool balance can tune translational stress. Partial suppression of *rars-1(gc47)* phenotypes by *tftc-5(S209L)* suggests that reducing tRNA abundance can alter the burden of uncharged tRNAs when aminoacylation capacity is impaired. Allele-specific suppression by *tftc-3(E109K)* supports the conclusion that the gland-cell phenotype arises from a defined defect in TFIIIC-dependent tRNA production rather than from non-specific reporter activation.

Overall, these findings suggest that specialized cells can have distinct translational weak points determined by their proteomic output. In pharyngeal gland cells, high expression of transcripts encoding cysteine-rich secreted proteins may create a particular dependence on cysteinyl-tRNA homeostasis. When TFIIIC function is reduced, this supply-demand relationship may become unbalanced. One possible consequence is a slowed decoding of specific codons in the ZIP-2 upstream open reading frame, promoting the shift from oORF to mORF that activates ZIP-2. The data above do not identify the relevant codons or directly measure this decoding event, but they motivate the hypothesis that ZIP-2 can sense cell-specific changes in tRNA availability. In this way, a general perturbation in tRNA production can produce a highly specific physiological response because different tissues place different demands on the translational machinery.

## Method details

### Strain maintenance

All strains were maintained at 20°C on NGM (Nematode growth media) ^25^ agar plates containing streptomycin at a final concentration of 250 μg/mL and seeded with OP50-1 *E. coli* carrying an integrated streptomycin resistance gene (CGC). We refer to it as OP50 or *E. coli*.

### RNAi treatment

*C. elegans* adults were bleached, and eggs were plated on a bacterial lawn of HT115 *E. coli* expressing RNAi from the Ahringer’s RNAi library ^26^. Each RNAi agar plate was 6 cm in diameter, contained 50 μg/ml ampicillin, and 5 mM IPTG and was seeded with 300 µl of individual overnight HT115 RNAi cultures grown in liquid LB supplemented with 50 μg/ml ampicillin.

### EMS mutagenesis and selection of mutants

Mutagenesis of *Ppgp-5::GFP* was done according to the published protocol ^25^. The aliquots of treated *C. elegans* were distributed on dozens of 10 cm NGM agar plates seeded with 10x concentrated *E. coli* bacterial lawn. F1 progeny were bleached, and their eggs were plated in aliquots on ten 10 cm NGM agar plates seeded with 10x concentrated *E. coli* lawn. F2 adults with the GFP expression in gland cells were cloned. Homozygote progeny were outcrossed up to five times with a parental strain and two times with N2 wild type strain. Approximately 12,000 haploid genomes were screened.

To identify mutations associated with gland-specific *Ppgp-5::GFP* expression under standard conditions, the mutant strain was outcrossed seven times. Seventeen sibling lines and the parental strain were then subjected to whole-genome sequencing.

To identify suppressors of gland-specific *Ppgp-5::GFP* upregulation, seventeen independent suppressor mutants were isolated and sequenced without outcrossing. Four of these mutants carried mutations in tftc-3, which was subsequently selected for CRISPR-based verification.

### Identification of EMS mutants

1. **Next-generation sequencing of EMS mutants**. DNA isolation, library construction and whole genome sequencing (WGS) with Illumina technology were performed according to a published protocol ^27^. Specifically, reagents for library constructions were obtained from New England BioLabs (NEBNext Ultra II DNA Library Prep Kit for Illumina (NEB#E76435S)) and used according to the instructions.
2. **Evaluation of the candidate gene using CRISPR.** WGS identified a handful of mutations, one of which, *tftc-5,* was chosen as a prime candidate. The genomic region of *tftc-5* gene contained two independent missense mutations, one of which, S209L, was highly conserved among nematodes. We used CRISPR editing to recapitulate the mutation in *Ppgp-5::GFP* animals. Injections were done as described previously ^28^.

### Drugs and metabolite treatment

Hygromycin B (Goldbio) was prepared as a 100 mg/ml stock solution in water, aliquoted, and frozen at −20°C. Unless otherwise stated, animals were treated by applying 300 µl of a 0.6 mg/ml or 3.3 mg/ml working solution in M9 buffer to the surface of an *E. coli* lawn on 6 cm NGM plates containing eggs or a synchronized population of animals, as indicated.

DL-propargylglycine, PAG, (Sigma, P7888) was freshly dissolved in M9 buffer at 5 mg/ml. A volume of 1-3 ml was applied to standard 3 cm plates containing mixed population of the *Ppgp-5::GFP* animals feeding on OP50 *E. coli*. GFP induction was scored the following day.

N-acetyl-L-cysteine (Sigma, A9165) was freshly dissolved in M9 to final concentration of 15 mM mM, pH was adjusted to 7.4 and 100 μl of the solution was topically applied to worms feeding on OP50 *E. coli*.

### RNA isolation

Worm pellets were flash-frozen in liquid nitrogen and then lysed by disrupting the cuticle with glass beads (Sigma, G8772) during repeated vortexing and high speed centrifugation.

RNA isolation was performed with Trizol Reagent (Invitrogen, 15596026) and Zymo RNA Clean and Concentrator (Zymo, R1013) according to the manufacturer’s protocols. RNA samples were analyzed on an Agilent TapeStation using TapeStation Analysis Software 5.1.

### Growth rate assay

Animals were bleached for egg-prep and eggs were left overnight in S-basal media for hatching. Synchronized L1 larvae were plated the following day on 6-cm NGM plates seeded with OP50 or *E. coli* lawns.

### Microscopy

Live and fixed *C. elegans* were visualized with AxioZoom.V16 (Zeiss) and AxioImager Z.1 microscopes (Zeiss) equipped with ORCA-Flash4.0 (Hamamatsu) and Axiocam HRc (Zeiss) cameras, respectively. Images were processed with Fiji (ImageJ).

## Statistical analyses

GFP reporter intensity was quantified in Fiji (ImageJ) and analyzed using GraphPad Prism 10 software (http://www.graphpad.com).

## Data Availability

All data generated or analyzed during this study are included in this published article and its Supplementary Materials.

## Acknowledgements

We thank Bimarzhan Assatova for assistance with the initial EMS screen, Himani Galagali for generating Supplemental Tables S2 and S4, and Omar Itani and Michael Crowder for the *rars-1(gc47)* arginine tRNA synthetase mutation. We thank WormBase for genome information and curation. Some strains were provided by the Caenorhabditis Genetics Center, which is funded by NIH Office of Research Infrastructure Programs (P40 OD010440). This work was supported by the NIH National Institute on Aging R01AG16636 and R01AG043184 to G.R.

## Author contributions

**MK**: Conceptualization, methodology, formal analysis, investigation, data duration, writing - original draft, and writing - review and editing. **GR**: Conceptualization, resources, writing - review & editing, supervision, project administration, and funding acquisition.

---

**Supplementary Table 5:** Experimental C. elegans strains.

| Experimental *C. elegans* strain | Source | Identifier |
|---|---|---|
| *rars-1(gc47)* | M. Crowder Laboratory | N/A |
| *Ppgp-5::GFP* | CGC* |  |
| *eef-1A.1(qu145);Ppgp-5::GFP* | Ruvkun Laboratory | GR2288 |
| *rars-1(gc47); Ppgp-5::GFP* | Ruvkun Laboratory | GR3793 |
| *zip-2(tm4248); Ppgp-5::GFP* | Ruvkun Laboratory | GR3794 |
| *zip-2(mg712); Ppgp-5::GFP, aka zip-2(-ATG_oORF);Ppgp-5::GFP* | Ruvkun Laboratory | GR3365 |
| *zip-2(mg812);Ppgp-5::GFP, aka zip-2(oORF_PTC28);Ppgp-5::GFP* | Ruvkun Laboratory | GR3653 |
| *tftc-5(mg816);Ppgp-5::GFP* | This study | GR3657 |
| *tftc-3(mg843);Ppgp-5::GFP, aka tftc-3(E109K);tftc-5(S209L);Ppgp-5::GFP* | This study | GR3795 |
| *tftc-5(mg844), aka tftc-5(mg816); zip-2(tm4248);Ppgp-5::GFP* | This study | GR3796 |
| *zip-2(tm4248)* | National BioResource Project (NBRP), School of Medicine, Tokyo Women's Medical University, Japan. |  |

\* Caenorhabditis Genetics Center

