## supplementary materials for "Translation of the abundant specialized proteins of particular cells causes cell-specific translational stress responses in *Caenorhabditis elegans*"

```
atg tat cac gca aag aca acc acc gat ttt aac atg ttc agt caa cag tgt tgc ttc atg
 M   Y   H   A   K   T   T   T   D   F   N   M   F   S   Q   Q   C   C   F   M
gac gag gcc ata cta tag ggg acg agg acg agg agg acg ggg agg tAT Gga gcc ggt
 D   E   A   I   L   -   G   T   R   T   R   R   T   G   R   Y   G   A   G
```

**Supplementary Figure 1. Structure of the *zip-2(mg812)* genomic locus.** The *zip-2(mg812), aka zip-2_ins* allele contains a 33-bp insertion (underlined) upstream of the mORF ATG start codon (blue, capitalized). The insertion disrupts the oORF sequence (orange) by introducing a premature in-frame stop codon (red).

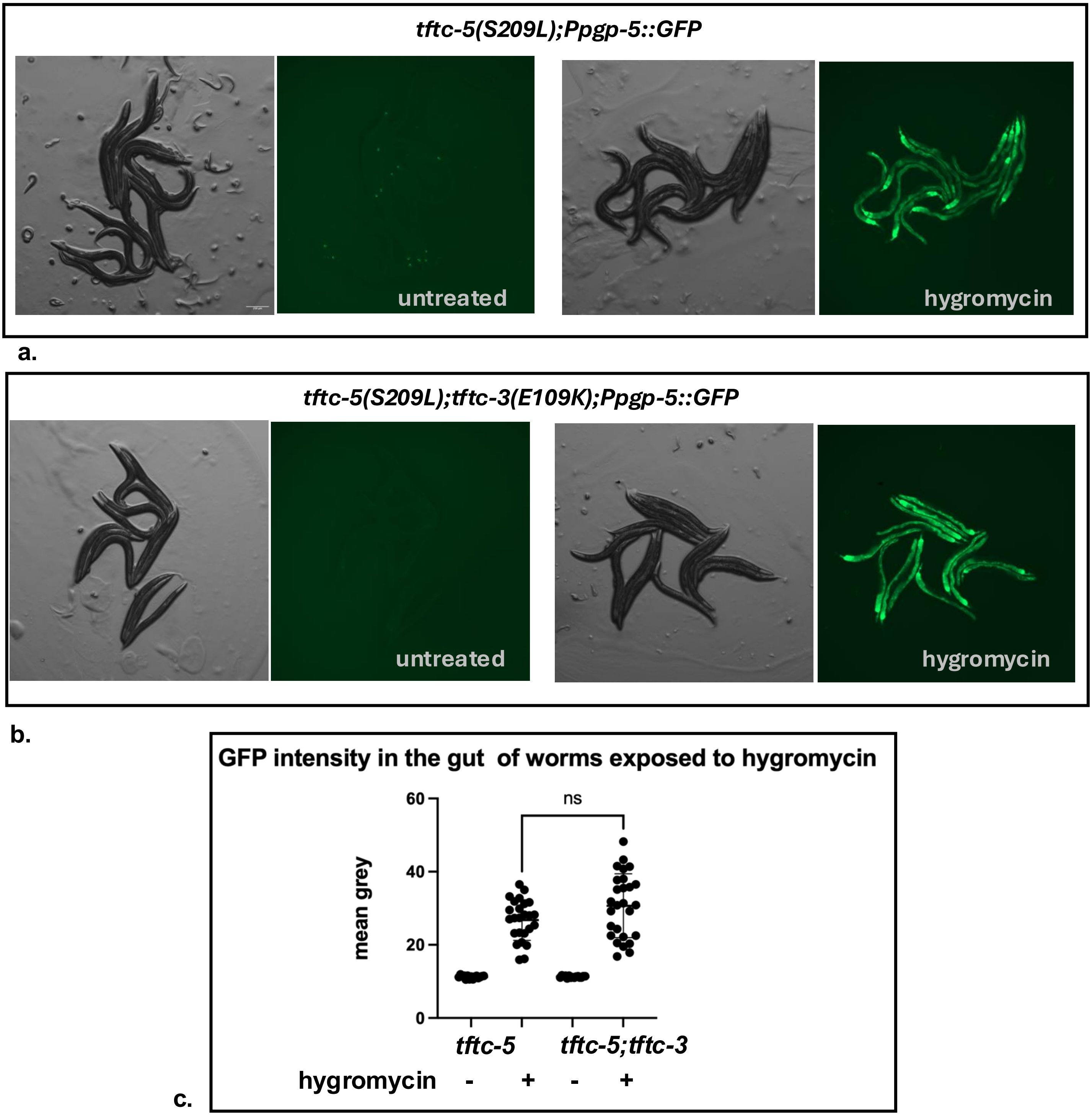


**Supplementary Figure 2. The *tftc-3(E109K)* mutation rescues *tftc-5(S209L)*-associated pharyngeal gland expression of *Ppgp-5::GFP* but not hygromycin-induced reporter upregulation.**

**a** and **b.** DIC and GFP images of *tftc-5(S209L)* mutants carrying the *Ppgp-5::GFP* reporter. Animals were maintained under standard growth conditions (left panels) or treated overnight with 3.3 mg/mL hygromycin (right panels). **a.** *tftc-5* mutants. **b.** *tftc-5* mutants carrying the CRISPR-generated *tftc-3* suppressor. **c.** Mean GFP intensity in the intestine of the indicated strains under the specified conditions.

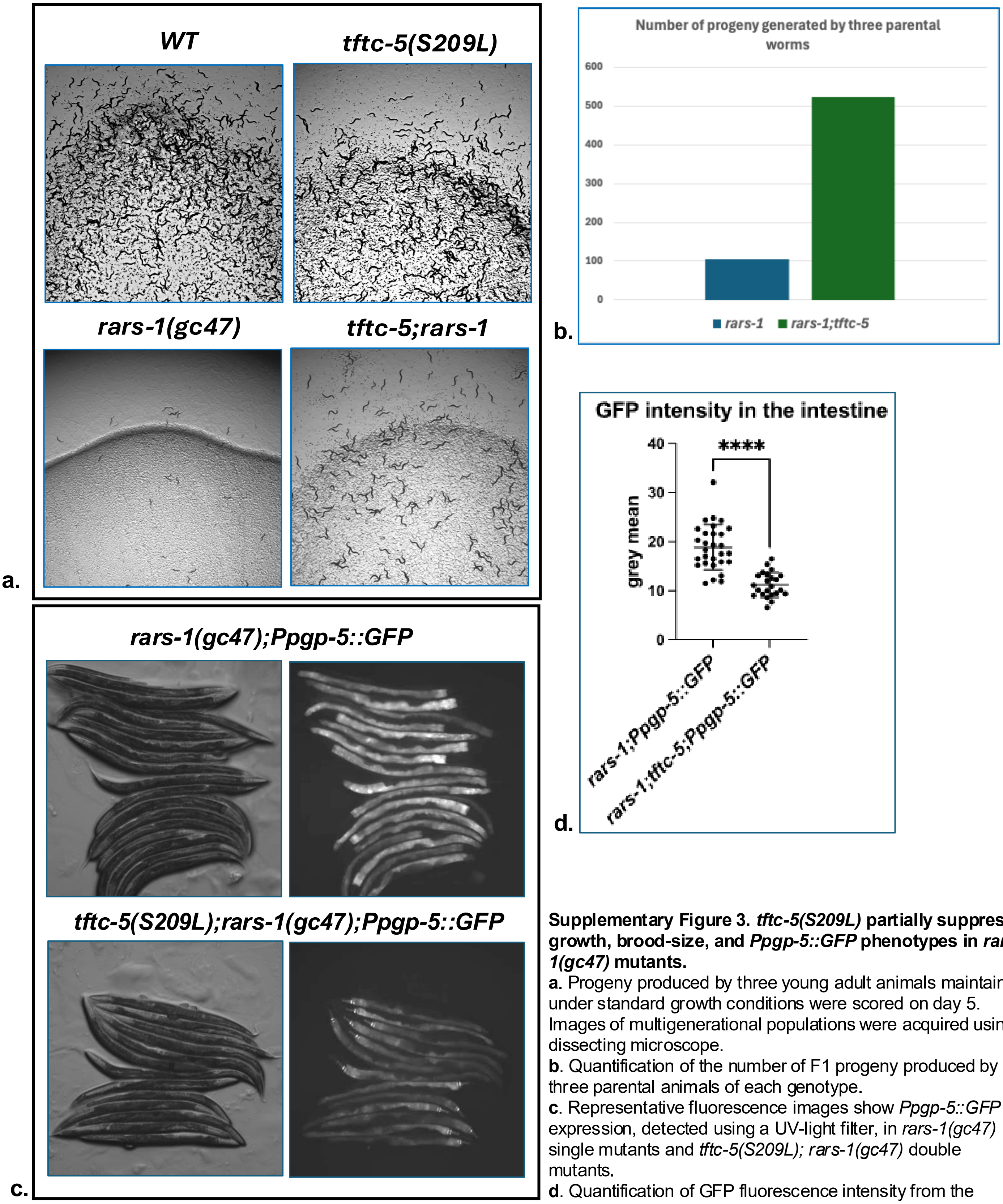


**Supplementary Figure 3. *tftc-5(S209L)* partially suppresses growth, brood-size, and *Ppgp-5::GFP* phenotypes in *rars-1(gc47)* mutants.**

**a.** Progeny produced by three young adult animals maintained under standard growth conditions were scored on day 5. Images of multigenerational populations were acquired using a dissecting microscope.

**b**. Quantification of the number of F1 progeny produced by three parental animals of each genotype.

**c**. Representative fluorescence images show *Ppgp-5::GFP* expression, detected using a UV-light filter, in *rars-1(gc47)* single mutants and *tftc-5(S209L); rars-1(gc47)* double mutants.

**d**. Quantification of GFP fluorescence intensity from the images shown in panel **c**.

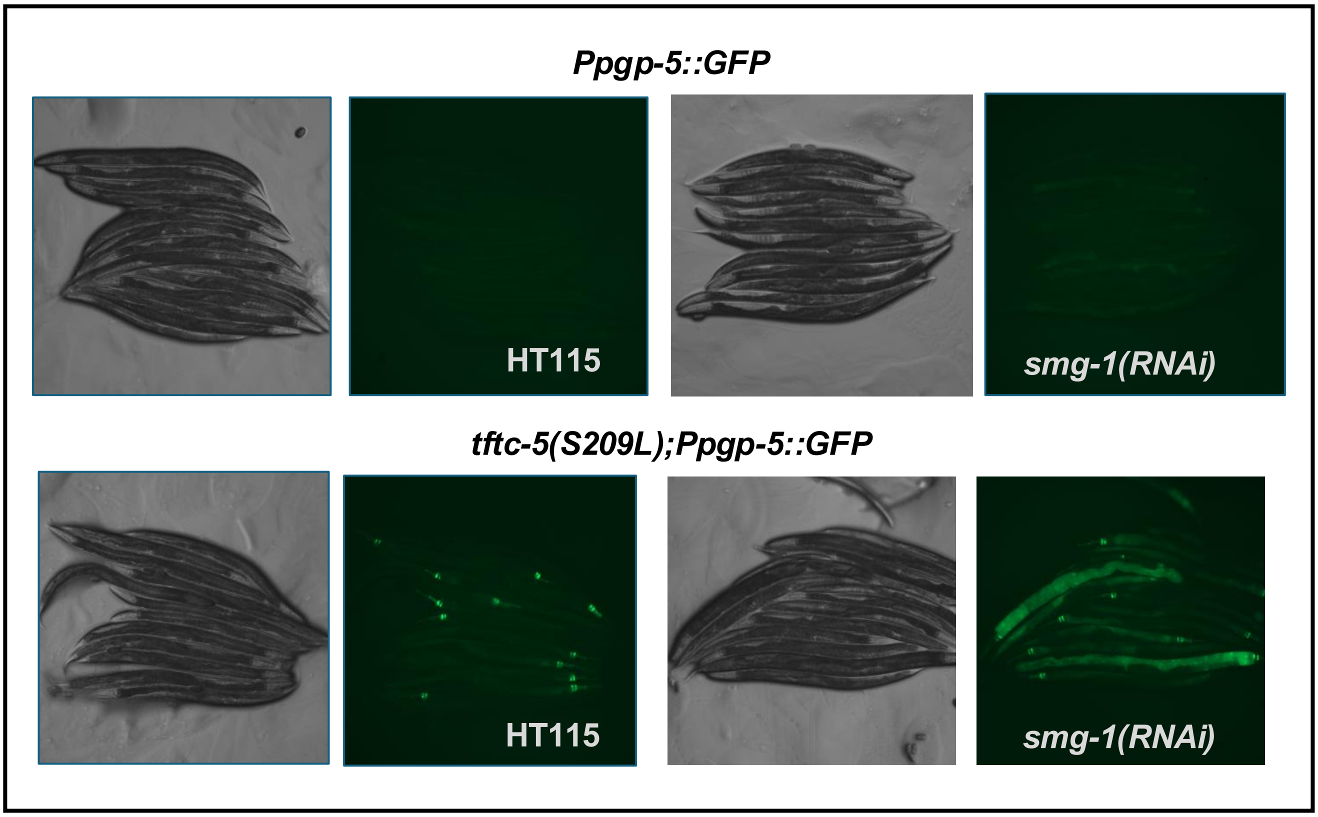


**a.**

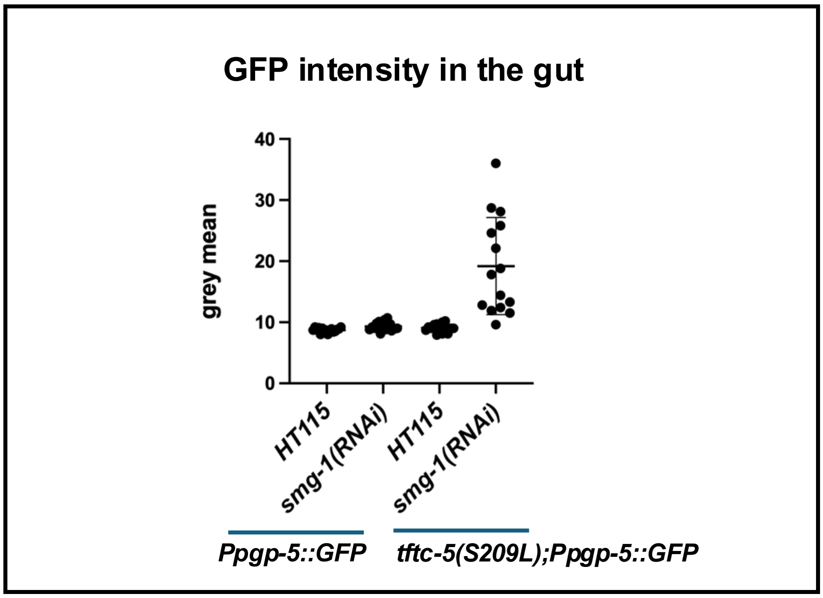


**b.**

**Supplementary Figure 4. Nonsense-mediated decay suppresses the intestinal response to the *tftc-5(S209L)* mutation.**

**a.** Representative DIC and GFP images of wild-type animals (upper panels) and *tftc-5(S209L)* mutants (lower panels) carrying the *Ppgp-5::GFP* reporter. Animals were grown from eggs on control RNAi plates or *smg-1* RNAi plates, as indicated.

**b.** Quantification of mean GFP fluorescence intensity in the intestine of the indicated strains grown under the indicated RNAi conditions.

### Supplementary Table 1.
### Top 25 highly expressed genes in g1 pharyngeal gland cells

| Gene name | Expression level, TPM | Cystein content | Secretory Status |
|---|---|---|---|
| *dod-6* | 250425 | ShK and ShKT domains | secreted |
| ***phat-7*** | 172198 | ShK and ShKT domains | secreted |
| T20G5.8 | 64370 | ShK and ShKT domains | |
| F15A4.6 | 61075 | | |
| ***phat-3*** | 23985 | ShK and ShKT domains | secreted |
| *msrp-7* | 21645 | | |
| ZK596.1 | 21512 | | |
| ***phat-5*** | 21303 | ShK and ShKT domains | secreted |
| ***phat-4*** | 18017 | ShK and ShKT domains | secreted |
| F41G3.10 | 14148 | ShK, CC and ShKT domains | secreted |
| R06F6.14 | 13915 | | |
| F35A5.2 | 11653 | | |
| *tag-293* | 10268 | | |
| M04G7.1 | 8616 | | |
| ***phat-6*** | 8258 | ShK and ShKT domains | secreted |
| F41G3.21 | 8078 | ShK and ShKT domains | secreted |
| M163.8 | 8064 | ShK and ShKT domains | secreted |
| *scl-5* | 5728 | cysteine-rich secretory | |
| *pqn-88* | 5641 | | |
| C30E1.9 | 5326 | | |
| *pqn-25* | 3748 | | secreted |
| Y8A9A.2 | 3449 | | secreted |
| *scl-6* | 3335 | cysteine-rich | secreted |
| *abf-2* | 3251 | cysteine-rich | secreted |
| *ttn-1* | 3092 | | |

**TPM - trabscripts per million**
the expected count of specific transcript in one million of total transcripts

### Supplementary Table 2.
### Cell Types enriched in Cysteine-Rich Proteins

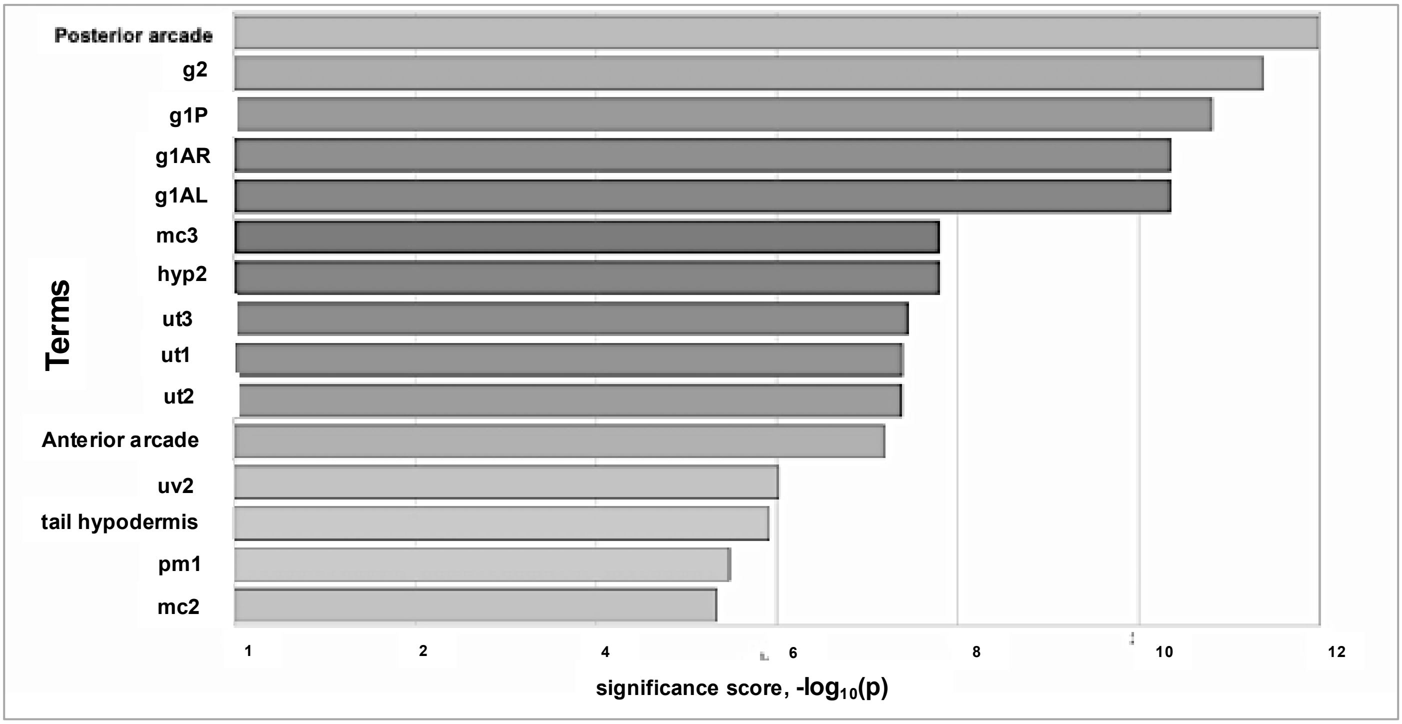

### Supplementary Table 3.
### Expression of aminoacyl tRNA synthetases in three cell types

| **G1** | | **G2** | | **Intestine** | |
|---|---|---|---|---|---|
| **Gene** | **Expression level** | **Gene** | **Expression level** | **Gene** | **Expression level** |
| ***cars-1*** | **193** | *tars-1* | 186 | *sars-1* | 259 |
| *tars-1* | 78 | *ears-1* | 101 | *ears-1* | 147 |
| *fars-2* | 61 | *sars-1* | 76 | *tars-1* | 131 |
| *lars-1* | 55 | *dars-1* | 62 | *pars-1* | 105 |
| *sars-1* | 47 | ***cars-1*** | **59** | *dars-1* | 103 |
| *wars-1* | 42 | *pars-1* | 55 | *mars-1* | 93 |
| *qars-1* | 38 | *aars-2* | 51 | *lars-1* | 87 |
| *aars-2* | 34 | *ears-2* | 49 | *hars-1* | 85 |
| *pars-1* | 29 | *iars-1* | 48 | *kars-1* | 75 |
| *yars-2* | 23 | *hars-1* | 48 | *iars-1* | 74 |
| *mars-1* | 22 | *kars-1* | 39 | *gars-1* | 70 |
| *nars-1* | 19 | *mars-1* | 34 | *nars-1* | 65 |
| *yars-1* | 17 | *rars-1* | 28 | *aars-2* | 58 |
| *ears-1* | 12 | *rars-2* | 28 | *yars-1* | 57 |
| *vars-1* | 12 | *iars-2* | 26 | *rars-1* | 57 |
| *nars-2* | 9 | *nars-1* | 25 | ***cars-1*** | **54** |
| *kars-1* | 9 | *yars-1* | 19 | *fars-1* | 52 |
| *ears-2* | 8 | *qars-1* | 19 | *qars-1* | 46 |
| *dars-1* | 7 | *nars-2* | 15 | *ears-2* | 41 |
| *hars-1* | 7 | *fars-3* | 15 | *pars-2* | 27 |
| *gars-1* | 5 | *lars-1* | 15 | *cars-2* | 25 |
| *fars-3* | 5 | *gars-1* | 14 | *fars-3* | 24 |
| *fars-1* | 4 | *sars-2* | 13 | *vars-1* | 21 |
| *iars-1* | 4 | *fars-2* | 7 | *yars-2* | 20 |
| *rars-1* | 3 | *aars-1* | 6 | *aars-1* | 20 |
| *pars-2* | 2 | *yars-2* | 4 | *fars-2* | 19 |
| *aars-1* | 1 | *cars-2* | 0 | *sars-2* | 19 |
| *sars-2* | 1 | *dars-2* | 0 | *wars-1* | 17 |
| *lars-2* | 1 | *fars-1* | 0 | *iars-2* | 17 |
| *iars-2* | 1 | *lars-2* | 0 | *nars-2* | 8 |
| *dars-2* | 0 | *pars-2* | 0 | *lars-2* | 8 |
| *cars-2* | 0 | *vars-1* | 0 | *dars-2* | 8 |
| *rars-2* | 0 | *wars-1* | 0 | *rars-2* | 5 |

### Supplementary Table 4.
### Number of tRNA genes vs. proteome demand

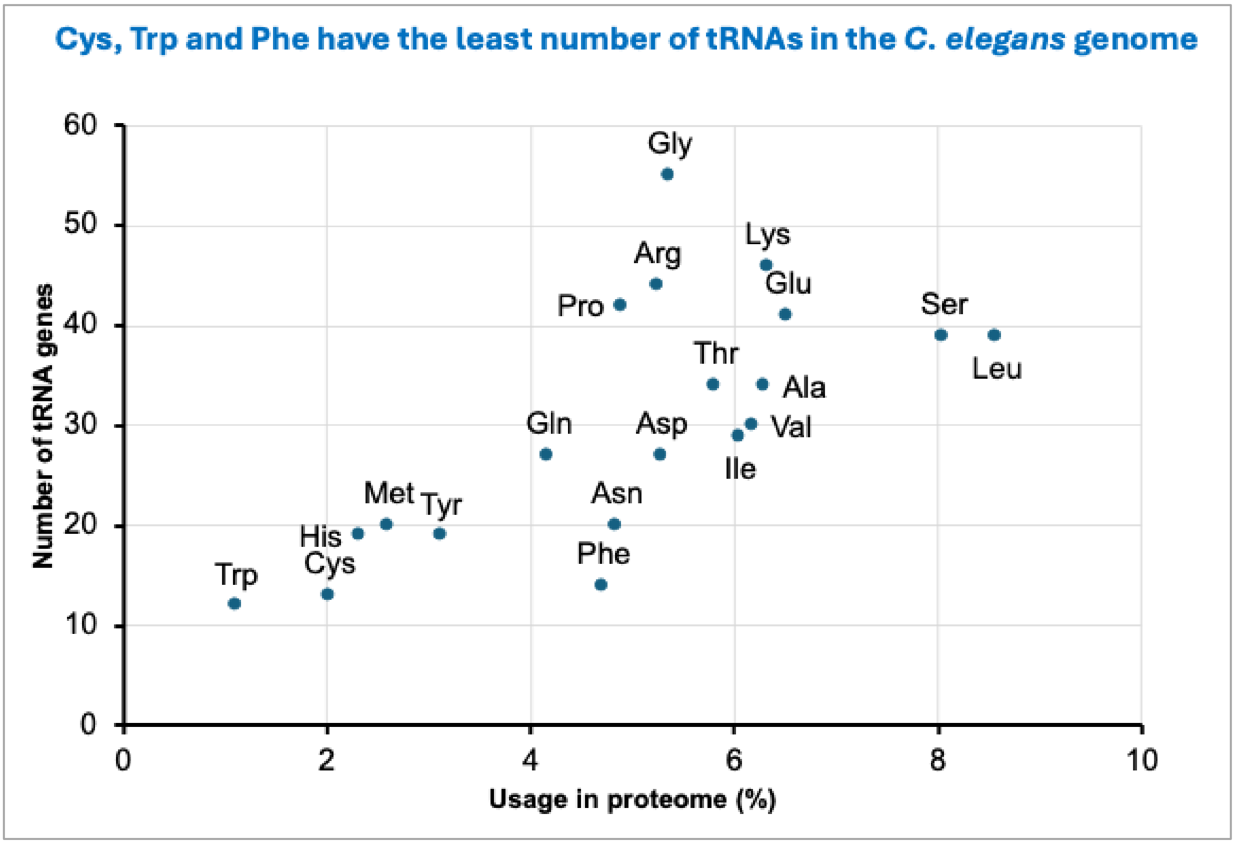

### Supplementary Data.

#### tRNA abundance tunes translational stress caused by aminoacylation defects

We asked whether altered tRNA abundance could modify stress caused by aminoacyl-tRNA synthetase dysfunction. To test this possibility, we examined the interaction between *tftc-5(S209L)* and *rars-1(gc47)*, a mutation that reduces arginyl-tRNA synthetase function [19]. The *tftc-5(S209L); rars-1(gc47)* double mutants showed partial rescue of the reduced brood size caused by *rars-1(gc47)* and partial suppression of ZIP-2-dependent *Ppgp-5::GFP* induction (Supplementary Figure 3).

This genetic interaction suggests that the level of tRNA transcription can tune the severity of translational stress. One interpretation is that reduced total tRNA abundance decreases the accumulation or impact of uncharged arginyl-tRNAs when RARS-1 activity is limiting. More broadly, these results indicate that ZIP-2 activation depends not only on aminoacylation capacity but also on the balance between charged and uncharged tRNA pools.
